# Odometry-based navigation dynamically reshapes entorhinal coding

**DOI:** 10.64898/2026.12.19.775469

**Authors:** Fabrizio Capitano, Jean-Yves Montenay, Laura Sylvander, Didier Louber, Vincent Hok, Francesca Sargolini, Pierre-Yves Jacob

## Abstract

The medial entorhinal cortex (MEC) is necessary for self-motion-based distance estimation, but how its neuronal activity supports this process remains unclear. We recorded single units and local field potentials in the MEC of rats performing a distance-estimation task on a linear track. The animals traveled one of three learned distances (30, 60 or 90 cm) in an outbound run, guided by either a tactile cue or by self-motion information alone. They then returned to the start for reward in an inbound run. Both grid cells and neurons lacking spatial tuning in an open field developed firing fields at the learned distances, both with and without the cue. This distance-related firing was most prominent during outbound runs, and was greatly reduced during inbound runs. During outbound runs, the speed-related theta oscillations frequency and the intrinsic theta rhythmicity of MEC neurons decreased with target distance, while spike–theta phase locking was preserved. In contrast, theta–low-gamma oscillations coupling was greater during inbound than outbound runs. These findings demonstrate that the MEC’s neuronal and oscillatory activity can be rapidly reconfigured between distance estimation and return, and suggest that the MEC supports an odometer-like process by flexibly recruiting spatial and non-spatial neurons.

## INTRODUCTION

Spatial navigation in mammals involves multiple cortical and subcortical structures, among which the medial entorhinal cortex (MEC) plays a pivotal role [1]. Electrophysiological studies have identified several functional cell types in the MEC, including grid cells, head direction cells, border cells and speed cells, whose joint activity provides a dynamic representation of the animal’s position, orientation and movement [1], [2], [3], [4]. In particular, the MEC is necessary for path integration and for self-motion-based linear distance estimation [5], [6], [7], [8]. However, the neural processes underlying self-motion-based navigation remain poorly understood, and it is unclear whether they involve exclusively spatial cells, or rather rely on a large MEC neural network extending to non-spatial neuronal populations.

Although the MEC is classically described as a hub of spatial coding, a large population of MEC neurons consistently respond to non-spatial features. Some of these neurons integrate non-spatial sensory inputs such as auditory and tactile information [9], [10], motor-related signals such as whisker movements [11], [12], or display cue-related activity [13], [14], [15], in coordination with spatial cells [10], [16]. This raises the possibility that cells lacking classical spatial tuning also contribute to spatial computations, although how they do so remains unclear. The theta rhythm acts as a fundamental temporal organizer of the MEC, by orchestrating individual cellular dynamics and the coordination of spatial and non-spatial information [17], [18]. Theta gathers neuronal activity into precise time windows through phase-locking [19], [20], and also modulates the amplitude of gamma oscillations, thereby coordinating information flow during navigation [21], [22], [23]. Consistently, perturbing theta disorganizes the local MEC network, disrupts the grid cell pattern while largely sparing head direction cells, and impairs self-motion-based navigation [5], [6], [24], [25], [26]. In humans, theta oscillation properties have also been correlated to the coding of goal distance during navigation tasks [27]. Theta is therefore well positioned to link MEC activity to self-motion-based navigation [7].

In this study, we investigated MEC neuronal spiking activity and oscillatory dynamics in animals performing a distance-estimation task [6]. In a linear track, animals learned to reach one of the three target distances (outbound run), using either a tactile cue or self-motion information, and then to return to the start (inbound run) to obtain a reward. This task allowed us to determine whether MEC single-unit activity and oscillatory dynamics differ between two behavioral phases with distinct computational demands : outbound runs, which require animals to estimate distances, and inbound runs, which do not. We found that both grid cells and neurons lacking spatial tuning exhibited distance-related firing during outbound runs, whereas neuronal activity was markedly reduced during inbound navigation. At the level of the local field potential, the frequency of MEC theta oscillations correlated with the distance traveled during outbound runs only, while theta-low-gamma coupling increased during inbound runs. Together, these results show that both MEC spiking activity and oscillations are dynamically reconfigured between outbound runs, when animals estimate distances, and inbound runs, when they retrace the distance they have just traveled. Such rapid reconfiguration may enable the MEC to implement odometer-like computations according to the demand of goal directed spatial navigation.

## MATERIALS AND METHODS

### Animals and surgery

Four Long Evans male rats (Janvier, Le Genest St-Isles, France) weighting 300-350 g at their arrivals were housed two per cage (42.5 cm long x 26.6 cm wide x 18.5 cm high) with *ad lib* food and water. They were kept in a temperature-controlled room (20°+/-2 °C) under a 12h/12h light/dark cycle. One week after arrival, animals were handled daily by the experimenter for 7 days. They were then placed on a food deprivation schedule that kept them at 85-90% of their free feeding body weight. During this period, they were habituated and trained in the distance estimation task. They were then implanted with tetrodes aimed at the MEC at the following coordinates : AP 0.4-0.6 mm in front of the sinus, 4.8-5.0 mm from the midline, and DV 1.5mm under the dura. Surgery was performed under sterile condition and general anesthesia (Ketamine 75 mg/kg /Medetomidine 0.25mg/kg. Postoperative treatment consisted of injection of antibiotic (Amoxicilin, 150 mg/kg) and of analgesic (Veterinary non-steroidal anti-inflammatory drug (NSAID) based on tolfenamic acid, 4mg/kg). After surgery, the rats were allowed 5-7 days of recovery. Once they recovered, neural activity was recorded in an open-field and then in the linear track.

### Microdrives and recording setup

Recordings were made using tetrodes, each composed of four twisted 17-µm polyimide-coated platinum-iridium (90%/10%) wires (California Fine Wire, CA), attached to an Axona Microdrive (Axona Ltd, Herts, UK). Before the surgery, the wire tips were gold-plated to reduce their impedance to 200-400 kΩ. Recordings were performed with a counterbalanced cable attached at one end to a commutator that allowed the rat to move freely. The other end of the cable was connected to the rat headstage. To record single units, the signals from each tetrode wire were further amplified 10,000 times, bandpass filtered between 0.3 and 6 kHz with Neuralynx amplifiers (Neuralynx, Bozeman, MT, USA), digitalized (32kHz), and stored by DataWave Sciworks acquisition system (DataWave Techologies, Longmont, CO, USA). Local field potentials (LFP) were recorded single-ended from one of the electrodes, simultaneously to single units. The signal was amplified 1000 times, sampled at 32 kHz, low pass-filtered at 500 Hz and stored with the unit data. Two light-emitting diodes (LEDs) of different colors, separated by 5 cm and attached to the headstage assembly, provided the position and the orientation of the rat’s head. The LEDs were imaged with a CCD camera fixed to the ceiling above the apparatus, and their position was tracked at 25Hz with a digital spot-follower.

#### Apparatus

In order to classify MEC neurons as spatial or non-spatial cells, recordings were made in a 150 cm diameter open field with 50 cm high walls surrounded by black curtains. The open field was polarized by a white cue card (30 cm width x 40 cm height) attached to the wall. Randomly scattering sugar pellets from a food dispenser located above the enclosures motivated animals running. Four ceiling lights lighted the open field and a non-tuned radio was fixed to the ceiling in a central position producing a background noise > 70 dB to mask uncontrolled directional sounds.

Recordings during the distance estimation task were made on the same day in a different room, in total darkness. The linear track was similar to the one use in Jacob *et al*. (2017). It consisted of a 120 cm-long and 12-cm-wide linear track with 15-cm-high Plexiglas white walls positioned 70 cm above the floor. The boundaries were 30-cm-high walls, one of them being used as the starting point and the rewarding area. The reward, a drop of sugar milk cream, was remotely distributed in a small cup by a stainless-steel cannula inserted through the wall and connected from behind through a 5 m-long tubing to a homemade automatic electronic pump device. A thin layer of water covered the floor of the linear track to neutralize olfactory cues. A non-tuned radio fixed to the ceiling in a central position produced background noise >70 dB to mask non-controlled directional sounds. Opaque curtains isolated the linear track from the rest of room.

The experimenter, computers and recording systems were located in an adjacent room in all recording experiments.

### Behavioral training and recording protocol

The training procedure in the linear track was identical to the one used in our previous study [6]. Training consisted of 3 phases. In the first phase, animals freely explored the track for 10 minutes during 3 days, in order to familiarize them with the device. During the second phase, rats had to learn to move away from the starting point until they reach a Plexiglas platform (15 x 12 x 0.5cm) located on the floor at a certain distance (either 30, 60 or 90 cm) (outbound run), and to go back to the starting point where they received a reward (inbound run). The trial was considered as correct when the animal put at least his forepaws on the platform before the turn. If the animal turned back before reaching the platform or if it walked over it, the trial was considered as incorrect and the reward was not delivered. The session was stopped after 15 correct trials, or after 5 minutes elapsed. Animals performed three sessions per day, one for each distance in pseudo-randomized order. Sessions were separated by a delay of 2 hours to avoid interference between distances. Once their performance was stable (60% of correct responses for each distance during two consecutive days), they were submitted to the third phase. In this phase, animals had to perform the same task under two consecutive conditions, a ‘cue’ condition with the platform located at one of the three target distances, followed by a ‘no-cue’ condition in which the platform was removed and the rats had to reproduce the same distance. A session under either condition was ended when the rat performed 15 correct trials or after 5 min elapsed. Each rat was tested every day for the three distances (in a pseudo-random order). Once the animals reached a stable performance (i.e. 60% of correct responses) in both cue and no-cue conditions, they underwent surgery. After recovery, animals were re-trained in the distance estimation task until they met the performance criterion again. Each session lasted 5 minutes (the criterion of 15 correct trials were removed to allow sufficient recording times for single unit and local field potential analyses). Then, recordings were performed daily and included a first 20-min free exploration session in the open field. If a grid cell activity coupled with theta oscillations in the LFP were clearly identified, recordings were further performed in the distance estimation task according to the behavioral protocol (*i.e.* three distances sessions with cue and no-cue conditions, separated by 2h-delay).

### Data analysis

#### Behavior

To assess animal performance we calculated the percentage of correct trials (i.e. accuracy). A trial was scored as correct when the animal put at least its two forepaws on the platform cue (in cue condition) or on its previous position (in no-cue condition) before the turn. An ANOVA repeated measures (with session as repeated factor and distance as categorizing factor) was used to analyze animal performance across days. For the recordings, we calculated the average performance for all sessions in each distance, and we compared cue and no-cue conditions using an ANOVA repeated measure (with distance as repeated factor and condition type – *i.e.* cue or no-cue – as categorizing factor).

Then, we calculated for every session the exact distance traveled by the animals in each trial. We used the x coordinates of the animal trajectory along the track (Matlab R2018a), with the leftmost position (the starting point) set to 0 cm. For each trial, the distance traveled was defined as the rightmost x coordinate reached by the animal before turning back to the starting point. To avoid erroneous identification of single trials because of LED swapping in the tracking or small head movements, which create brief back-and-forth fluctuations in the x coordinate, we applied a threshold of 15 cm for minimal run length in each trial. We then calculated the distribution of all distances traveled by each animal for all three distances using a bin size of 1 cm. Identifying the rightmost and leftmost coordinates of each trial also allowed us to identify outbound runs (from the starting point to the rightmost coordinate) and inbound runs (from the rightmost coordinate back to the starting point).

#### Spike sorting

Spike sorting was done manually using the graphical cluster-cutting software Offline Sorter (Plexon). Units selected for analysis were well-discriminated clusters with spiking activity clearly dissociated from background noise. Units that were lost before the ongoing recording session was completed were not used for further analysis. Units having interspike intervals < 2ms (refractory period) were removed due to poor isolation, as were cells with a peak firing rate ≤ 1Hz. To prevent repeated recordings of the same cell over days, recurring clusters on the same tetrodes in the same cluster space across recording sessions were only analyzed the first day. A total of 251 cell clusters was accepted from which 20 were classified as grid cells based on their grid score.

#### Firing activity in the open field

##### Rate maps and 2D autocorrelogram maps

Rat emaps were generated by dividing the environment into square bins, each 2.5 × 2.5 cm in size. Spikes per bin were divided by the time spent in that bin to provide a raw firing rate map. Smoothed firing rate maps were then generated using a boxcar procedure in which the firing rate in each bin was replaced by that of the mean of itself plus the immediately surrounding bins. The firing rate of the cell was color-coded from low (light blue) to high (dark red). In both raw and smoothed rate maps, pixels that were not visited by the rat were displayed in white. Spatial autocorrelograms of rate maps were used to assess the periodicity, regularity, and orientation of grid cells with multiple firing fields in the open field. 2D autocorrelograms were based on Pearson’s product-moment correlation coefficient with corrections for edge effects and unvisited locations. With λ(x,y) denoting the average firing rate of cells at location (x,y) the autocorrelation between fields with spatial lags of tx and ty was estimated as :

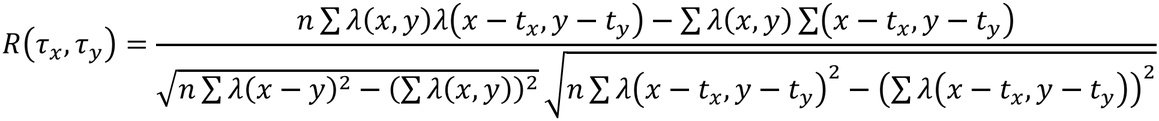

where the summation is overall n pixels in λ(x, y) for which the rate was estimated for both λ(x, y) and λ(x – tx, y – ty).

##### Grid scores

In the open field, the degree of spatial periodicity (grid score) was determined for each recorded cell by selecting the six closest fields around the center of the autocorrelation map. The Pearson correlation was obtained between this map and its rotation at 60° and 120° degrees on one side and 30°, 90°, and 150° on the other. A grid score was defined as the difference between the minimum value in the first group and the maximum value in the second group. We then used a shuffling procedure to classify the grid cells based on their 2D grid score. We rotated the spike times with respect to the position vector by a random time drawn uniformly from the interval between 20 s and the recording duration minus 20 s. This procedure was repeated 400 times per cells (251 cells × 400 rotations = 100 400 rotations). For each rotation, we reconstructed the rate map and the autocorrelation map, and we calculated the grid score. We used the distribution of the scores from all rotations in all recorded cells to fix the statistical threshold (the ninety-fifth percentile of the distribution). All cells whose grid score was greater than or equal to this value were assigned as grid cells. The value of the ninety-fifth percentile was 0.48. As a result, 20 cells were categorized as grid cells.

##### Field spacing

Field spacing of the grid cells in the open field was defined as the average distance of the six vertices of the hexagon and the central peak in the 2D autocorrelogram.

#### Firing activity in the linear track

##### Rate maps and firing field identification

Rate maps in the linear track were constructed using the same procedure as in the open field, except that only x-coordinates were considered (linear rate maps). Mean firing rate for each cell was expressed as the mean firing of all spatial bins in the rate map. A firing field was selected if it contained at least 5 contiguous pixels with a firing rate above one third of the maximum firing rate. The position of the field in the linear track corresponded to the position (in cm) of the spatial bin with the highest firing rate. Then, we computed the distribution of field positions along the linear track for all recorded cells and fitted a kernel density estimate. We also calculated the percentage of cells showing one or several firing fields at the three target distances (30cm, 60cm and 90cm) in cue and no-cue conditions.

##### Outbound and inbound rate maps

We constructed the linear rate maps independently for outbound and inbound runs and we calculated the mean firing rate and perform firing field selection for each type of runs independently. We calculate the cell’s rate change (Δ_R_) for cue and no-cue condition as in [28] :

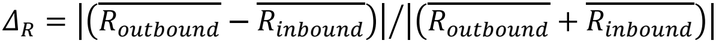

A score of 1 indicates a maximal rate change, and a score of 0 indicates no rate change.

#### Local Field Potential and cells intrinsic firing

The LFP signal was originally sampled at 32kHz and then resampled at 512Hz before any further analysis using the inbuilt MATLAB function *resample*. The spectrogram for each recorded session was calculated with a Morlet wavelet transform using 0.05 as spacing between different scales [29]. The power in each frequency band was z-scored along the time scale for each outbound and inbound run in order to evaluate within-trial variation. The frequency bands were defined according to commonly accepted intervals as : 2Hz<Delta<4Hz ; 4Hz<Theta<12Hz ; 13Hz<Beta<25 ; 25Hz<Low-Gamma<55Hz ; 55Hz<High-Gamma<100Hz. Only correct trials with a Theta/Delta ratio>1 were used to exclude signals contaminated by noise or big movement artifacts. The spectrogram was binned by using the rat’s position along the track as determined by LED position using 2.5cm bins. The z-scored powers within each spatial bin obtained for each outbound or inbound run were then averaged for each recording session.

##### Cross-frequency coupling

The modulation of gamma amplitude by the theta phase was computed by applying the Hilbert transform on the band-pass filtered signal (https://github.com/buzsakilab/buzcode/blob/master/analysis/lfp/bz_Filter.m) to obtain the phase of the theta oscillation and the amplitude of low-gamma and high-gamma oscillations. The cross-frequency coupling (CFC) was quantified for each outbound or inbound trial as a modulation index (MI) [30]. The MI obtained for each outbound or inbound run were then averaged for each recording session. The difference between the CFC during outbound and inbound runs was statistically analyzed by using a paired Wilcoxon signed rank test.

##### Spike phase-locking to theta oscillations

We investigated the relationship between single unit activity and LFP theta oscillations during outbound runs. First, the intrinsic firing frequency of cells in the theta band was extracted from the Fast Fourier transform (FFT) of the cell spike-time autocorrelation sequence with 10 ms bins. Cells with a power value greater than three times the average of the power of the whole FFT band were classified as theta modulated. Only theta modulated cells were used for the spike phase-locking analysis. For the LFP, we applied a Hilbert transform to obtain the phase vector of theta oscillations ranging from 0 to 360° (180° corresponds to the trough). For each theta modulated cell we identified the LFP theta phase vector of each spike and calculated the circular distribution of spike phase angles with 20° bins. We quantified and tested the statistical significance of the phase locking by calculating the Rayleigh vector length, the preferred spike phase angles and by applying the Rayleigh test. Then, we calculated the percentage of phase locking cells and the mean vector length for each distance and each condition. If cell activities are locked to the theta phase, we should expect a bimodal distribution at opposed phases of the preferred spike phase angles, for each distance and each condition. To test significance of this bimodal distribution, we used a double angle procedure before calculated the Rayleigh test.

#### Histology

At the completion of the experiment, rats received an overdose of pentobarbital and were perfused intracardially with 0.9% saline followed by 4% formaldehyde. The brains were removed, stored 1 day in formaldehyde, followed by a 30% sucrose solution, and finally frozen with dry ice. 30-μm-thick sagittal sections were mounted on glass slides and stained with cresyl violet. The positions of the tips of the electrodes were determined from digital pictures, acquired with a Leica Microscope (Wetzlar, Germany) and imported in an image manipulation program (Gimp 2.8, distributed under General Public License).

#### Statistics

Statistical tests included one-sample and two-sample Student’s *t*-test assuming equal variances, Pearson’s correlations, χ² test, one-way ANOVA and ANOVA with repeated measures whenever it was appropriate, non-parametric Wilcoxon test. Rayleigh test was used for circular statistics. Newman-Keuls post hoc was used when ANOVA indicated a significant main effect or a significant interaction. All Pearson’s correlation coefficients were Fisher z-transformed for statistical analysis.

## RESULTS

### Behavior

During training, animals learned to reach a tactile cue (outbound run) and then returned to the starting point (inbound run), where they received a reward (cue condition). Animals needed an average of 6 days to learn this procedure for all three distances (Figure 1A). From day 7, animals performed the distance task in the cue condition immediately followed by the no-cue condition, in which animal had to run the same distance in the absence of the tactile cue. Rats performed well at 30 cm, where correct responses were immediately above the learning criterion, whereas they needed 6 and 11 additional days to reach the criterion of 60% correct responses for the 60 cm and 90 cm distances, respectively (Figure 1B). These results indicate that the greater the distance to be estimated, the longer it takes to reach good performance.

**Figure 1:**
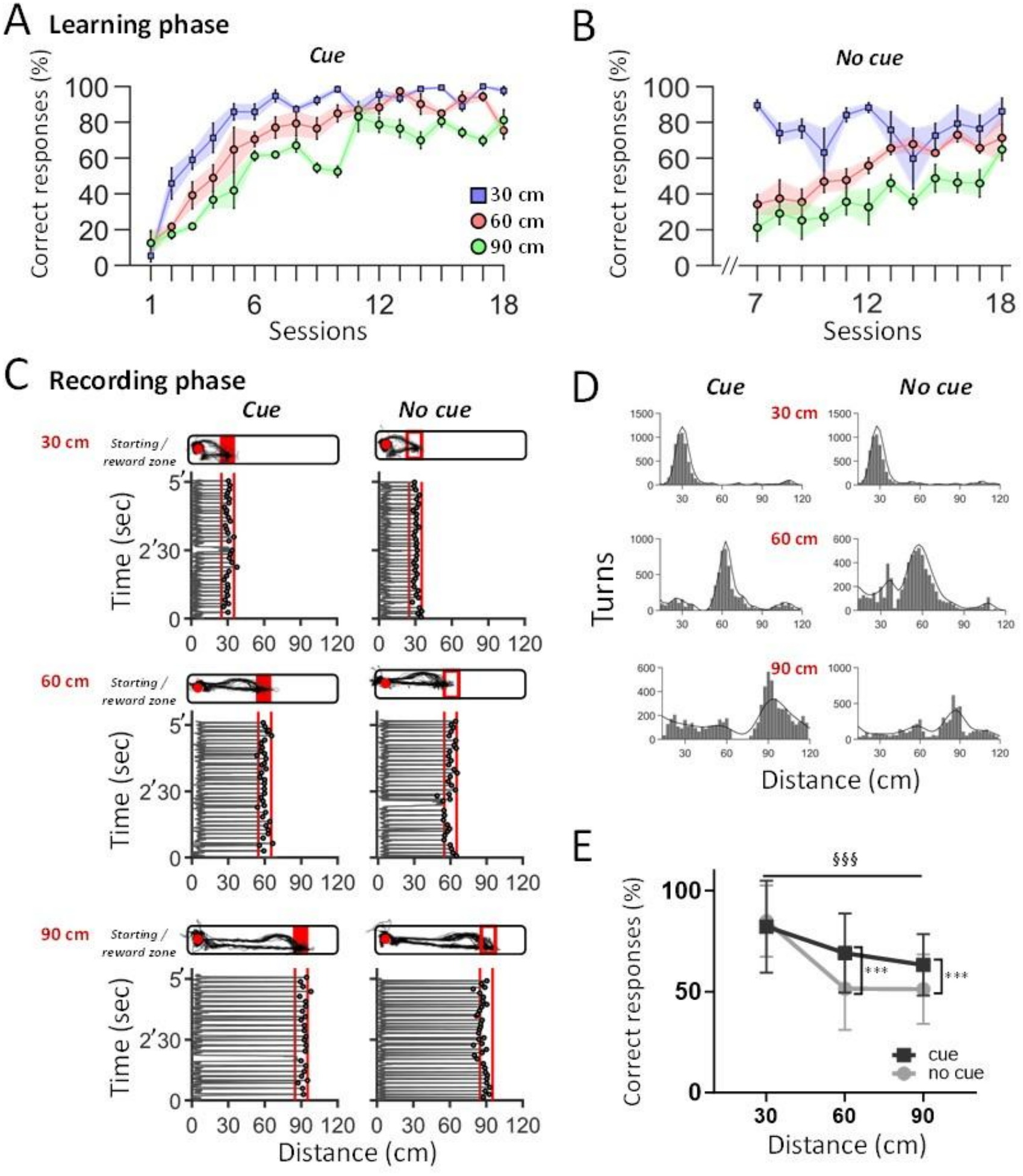
Behavioral results. **A-B.** Accuracy (i.e. mean percentage of correct responses) over the 18 learning sessions for the three distances (30cm, 60cm and 90 cm) with the tactile cue (A), and without the tactile cue (B). Animals learned the distance estimation task with the tactile cue after 6 sessions (more than 60% of correct responses for all distances) and performed correctly both cued and no-cue conditions after 18 sessions. C. Examples of all trajectories of an animal during the recording phase in both cue (left) and no-cue conditions (right) at 30cm, 60 cm and 90 cm distance. Top : 2D trajectories of an animal. The animal started from the reward zone (red dot) and turned at the tested distance when the cue is present (filled red rectangle-cue condition) or removed (blank red rectangle - no-cue condition). Bottom : trajectories over the time (grey line) with turns (black dots). The distance tested is shown by vertical red lines. **D.** Distribution of animals turns for each distance session (30cm, 60cm and 90cm) in both cue and no-cue conditions. The fitting of the kernel density estimates for each distribution are shown in black. **E.** Animal performances during the recording phase. Animat accuracy significantly decreased at 60 cm and 90 cm in non-cue condition. Repeated measure ANOVA, §§§ p<0.001, Newman-Keuls post hoc test, ***p<0.001.

Once the learning criterion of 60% was achieved for all distances (day 18), animals were implanted with tetrodes to record MEC activity. After re-training, animals underwent 38 sessions in both the cue and no-cue conditions for each distance, during which MEC cell activity and LFP were recorded. Rats performed the task correctly in both conditions. Figure 1C shows examples of animal paths during a cue session and the subsequent no-cue session for each distance. Figure 1D shows the distribution of distances traveled, with kernel density estimates, across all recording sessions for the three distances. A repeated-measures ANOVA on performance accuracy revealed an effect of condition, an effect of distance, and an interaction between the two factors (Figure 1E ; condition : F(1,74) = 23.588, p < 0.001 ; distance : F(2,148) = 72.835, p < 0.001 ; distance × condition : F(2,148) = 5.418, < 0.001). Newman-Keuls post hoc analysis showed that performance decreased with distance in both cue and no-cue conditions, and that performance was significantly lower in the no-cue than in the cue condition only at 60 cm (p < 0.001) and 90 cm (p < 0.01), but not at 30 cm (n.s.). These behavioral results replicate our previous study [6] and confirm that animals used self-motion information to estimate distances in the no-cue condition.

### Both grid cells and non-spatially modulated cells fired at the three distances

We analyzed MEC neurons from the first to the last recording day on which a grid cell was identified in the open field, including intervening sessions without any recorded grid cells. Histology confirmed that all cells included in the analysis were located in the MEC (Supplementary Figure 1). In total, 251 neurons were recorded (Supplementary Table), of which 20 were identified as grid cells (Supplementary Figure 2). For the distance task, we represented the animals’ trajectories (X coordinates) as a function of time and constructed one-dimensional rate maps for each cell. Both grid cells (Figure 2A) and cells lacking spatial modulation in the open field (Figure 2B) fired at the three learned distances in both the cue and no-cue conditions. At the population level, linear rate maps (Figure 2C) showed that a large proportion of MEC neurons increased their firing at these distances, as well as at the end of the linear track (note that at the end of the track, spatial positions were undersampled as the animals, being proficient at the task, rarely needed to run all the way to the end and did so only occasionally, as exploratory behavior) (see Supplementary Figure 3 for separate analysis of non-spatial cells and grid cells). Spatial correlations between the rate maps of cue and no-cue conditions were high and significantly greater than 0 at all distances (Figure 2D ; one-sample t-test on Fisher z-transformed values, p < 0.001 for all distances), but declined significantly with increasing distance (one-way ANOVA, F(2,703) = 55.59, p < 0.001), indicating that spatial activity patterns were less preserved between conditions at greater distances. Post hoc Tukey tests showed that all pairwise comparisons were significant (30 vs 60 cm, 30 vs 90 cm and 60 vs 90 cm ; p < 0.001 for all comparisons). Compared to the cue condition, the mean firing rate decreased significantly in the no-cue condition at 60 cm and 90 cm, but not at 30 cm (Figure 2E ; 30 cm : t(484) = −1.7621, n.s. ; 60 cm : t(484) = −5.07601, p < 0.001 ; 90 cm : t(484) = −10.0238, p < 0.001).

**Figure 2:**
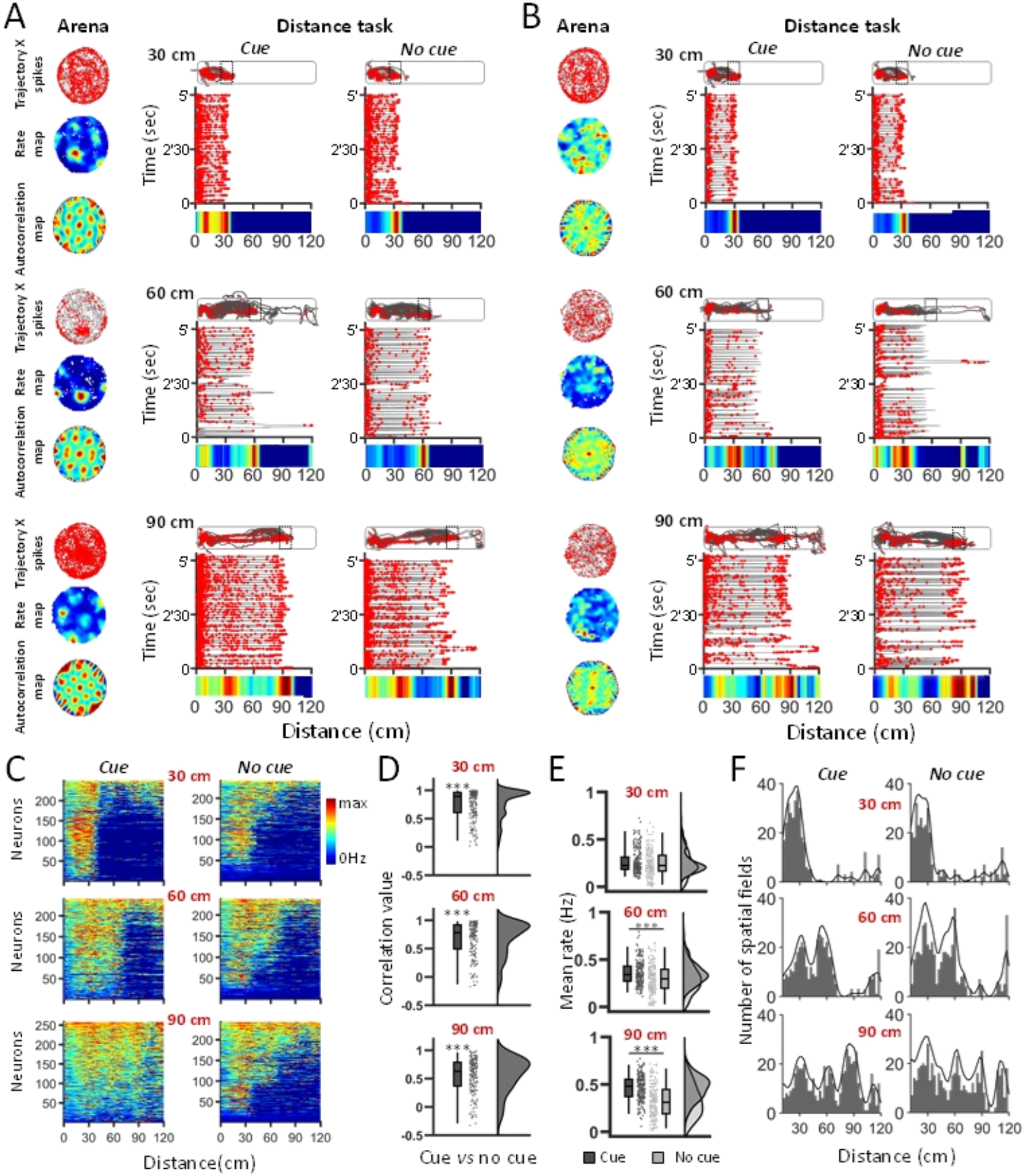
MEC neurons fired at learned distances. **A-B.** Examples of three grid cells (A) and three non-spatial cells recorded in the open field (left) and in the distance estimation task in both cue (middle) and no-cue (right) conditions for each distance. Left: recording in the open field ; top, animal trajectory (grey line) with spikes superimposed (red dots); middle, firing rate map colored according to the cell firing rate from blue (no activity) to red (maximum firing rate); bottom, 2D autocorrelogram map colored according to autocorrelation value from -1 (blue) to 1 (red). Right: recording in the distance estimation task : top, animal trajectory (black line) with spikes superimposed (red dots, the distance to turn is shown by the dashed black rectangle) ; middle, trial-by-trial animal’s trajectory (grey line) with spiked superimposed (red dots); bottom, color-coded linear rate maps. **C.** Color-coded rate maps from all MEC cells, in both cue (left) and no-cue (right) conditions for each distance (top : 30cm, middle : 60 cm, bottom : 90cm). MEC cells activity increased at the three target distances regardless of the distance to turn. **D.** Spatial correlation between cue and no-cue linear rate map (box plot, individual data and distribution) for each distance. On sample t-test (0 as hypothetical value), *** p<0.001 **E.** Mean firing rate of linear rate maps for both cue (dark grey) and no-cue (light grey) conditions for each distance (box plot, individual data and distribution). Paired t-test, *** p<0.001. **F.** Distribution of detected spatial fields in both cue (left) and no-cue (right) conditions for each distance. Three peaks are clearly observed at the three target distances.

The distribution of place field locations along the track, and the peaks of the fitted kernel density estimates, confirmed that MEC spatial activities clustered at the three learned distances and at the end of the track in both conditions (Figure 2F). In the 60 cm and 90 cm sessions, animals passed through learned distances that were not the target (30 cm in the 60 cm sessions ; 30 and 60 cm in the 90 cm sessions), we therefore asked whether cells activated differently at the target distance compared to the other learned distances, or responded similarly to all distances. We ran a mixed-effects analysis on the linear rate maps (16 bins of 7.5cm) of the 60 cm and 90 cm sessions in both conditions. Results showed an effect of distance (F(2.124, 1038) = 73.34, p < 0.001), an effect of condition (F(1, 502) = 4.959, p < 0.05), and no interaction (F(23, 11234) = 1.097, n.s.). Tukey’s post hoc tests showed that, when the target distance was 60 cm, the firing rate differed significantly between 30 cm and 60 cm in the no-cue condition (p < 0.001) but not in the cue condition (n.s.). For 90 cm, results were similar : significant differences were found only in the no-cue condition, between 30 and 90 cm (p < 0.001) and between 60 and 90 cm (p < 0.001), with no difference between 30 and 60 cm. These results indicate that, in the cue condition, neurons had similar activity at all learned distances whether or not they were the target. In contrast, in the no-cue condition, firing rate decreased at the target distance relative to the other learned distances.

Altogether, these results show that all MEC cells (grid cells and non-spatial cells) developed spatial activities in the distance estimation task, that discriminate between the target distance and the other learned distances exclusively, in the no-cue condition.

### Distance-related firing occurred during outbound runs

We hypothesized that outbound and inbound runs rely on different behavioral and/or memory processes : during the outbound runs, animals integrate self-movements to correctly estimate which distance they have to travel among the three learned distances, whereas during the inbound runs they had simply to travel back to the starting point, therefore retracing the distance they had just traveled. We constructed separate rate maps for outbound and inbound runs for each neuron. To compare activities, we normalized maps by dividing the firing rate in each bin of the inbound rate maps by the peak firing rate of the corresponding outbound rate map. Cells were predominantly active during outbound runs and strongly decreased their firing rate during inbound runs. As a result, spatial activity at the three distances was observed exclusively during outbound runs (Figure 3A–C). To quantify this effect we calculated a rate change index as the difference between the firing rate of inbound and outbound runs of cue and no-cue conditions (Figure 3D). The index was significantly positive between outbound runs and inbound runs in both conditions (one sample t-test, cue : t(686) = 29.55, p < 0.001 ; no-cue : t(686) = 29.52, p < 0.001), whereas no rate change was observed between outbound runs of the cue and no-cue conditions (one-sample t-test : t(720) = 1.429, n.s.). Moreover, a one-way ANOVA with Tukey post hoc tests showed that the rate change differed significantly in all three comparisons (F(2) = 261.3, p < 0.001 ; Tukey, p < 0.001 for all comparisons). Thus, MEC firing rate was modulated by the behavioral state associated to inbound and outbound runs, irrespective of the presence of the cue.

**Figure 3:**
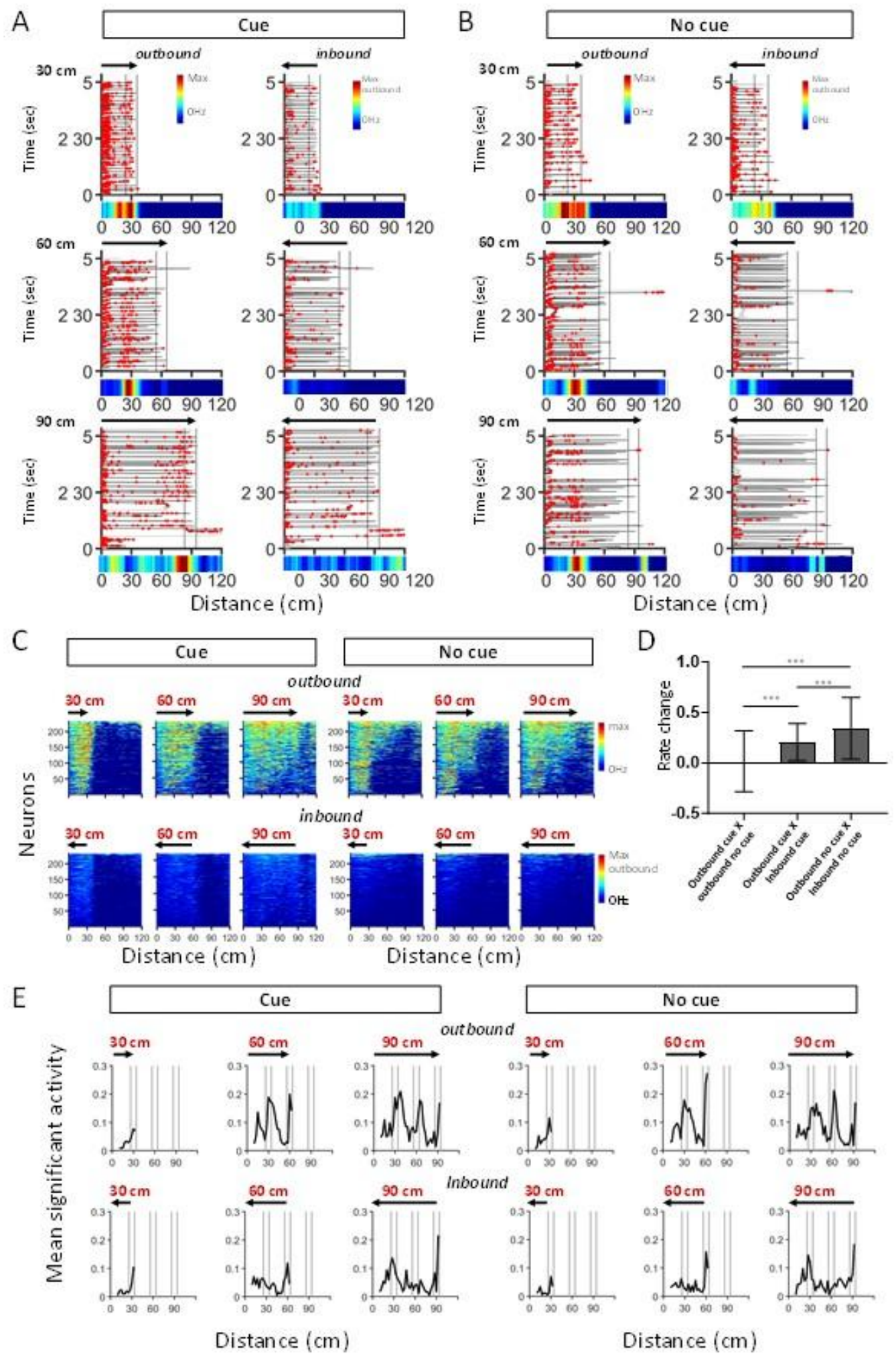
MEC neuron activity in outbound and inbound runs. **A-B.** Three examples of MEC cells activity in cue (A) and non-cue (B) conditions. For each distance is shown the trial-by-trial animal’s trajectories (grey line) with spiked superimposed (red dots) (top) and the linear rate maps (bottom) for the outbound (left) and the inbound trajectories (right). The color code of each inbound rate map is from zero to the maximal firing value of the corresponding outbound rate map. Distance-related firing was observed exclusively during outbound runs. **C.** Color-coded rate map in both cue (left) and non-cue (right) conditions for all MEC cells for each distance during outbound and inbound runs. **D.** Average rate change between the rate maps of the outbound and the inbound runs, for cue and no-cue conditions. §§§ p<0.001, Tuckey post hoc test. **E.** Distribution of mean significant activity in each bin (the z-score was calculated for each bin of each rate map and assigned it a value of 1 (z > 1.96),-1 (z < -1.96) or 0 (-1.96 s z < 1.96) for each distance during outbound and inbound runs for cue and no-cue conditions.

Finally we analyzed more specifically the spatial activity of MEC neurons at the target and learned distances during outbound and inbound runs. First, we determined the distribution of firing field locations, defined as the peaks of kernel density curves fitted to the linearized rate maps. During outbound runs, MEC neurons displayed firing fields at all learned distances (Supplementary Figure 4A), whereas during inbound runs, fields occurred almost exclusively at the target distance (Supplementary Figure 4B).

To assess the statistical significance of these spatial activities we computed the z-score of each spatial bin of the outbound and inbound rate maps, and assigned a value of 1 (z > 1.96), −1 (z < −1.96) or 0 (−1.96 ≤ z ≤ 1.96). The means bin values confirmed an increase in firing at the learned distances only for outbound runs, in both conditions. In contrast, inbound runs showed no clear peak of significant activity at the learned distances (Figure 3E).

### Grid cells showed distance-related firing during outbound runs

Out of the 20 grid cells, only 10 (for 30 cm) to 11 (for 60 and 90 cm) remained active during the distance estimation task. Restricting the analysis to these grid cells yielded results similar to those observed for the overall MEC population. Figures 4A and 4B show linear rate maps of grid cells recorded during the distance task. Grid cells were active at the learned distances in both conditions. Visual inspection suggested that the mean firing rate of grid cells peaked at the three distances in the cue condition particularly at 30 cm, whereas in the no-cue condition it decreased markedly. Grid cell firing rate changed between outbound and inbound runs in both conditions, and also between the cue and no-cue conditions (Figure 4C ; one-sample t-test, outbound cue vs outbound no-cue : t(31) = 2.390, p < 0.05 ; outbound cue vs inbound cue : t(31) = 6.880, p < 0.001 ; outbound no-cue vs inbound no-cue : t(31) = 5.087, p < 0.001).

**Figure 4:**
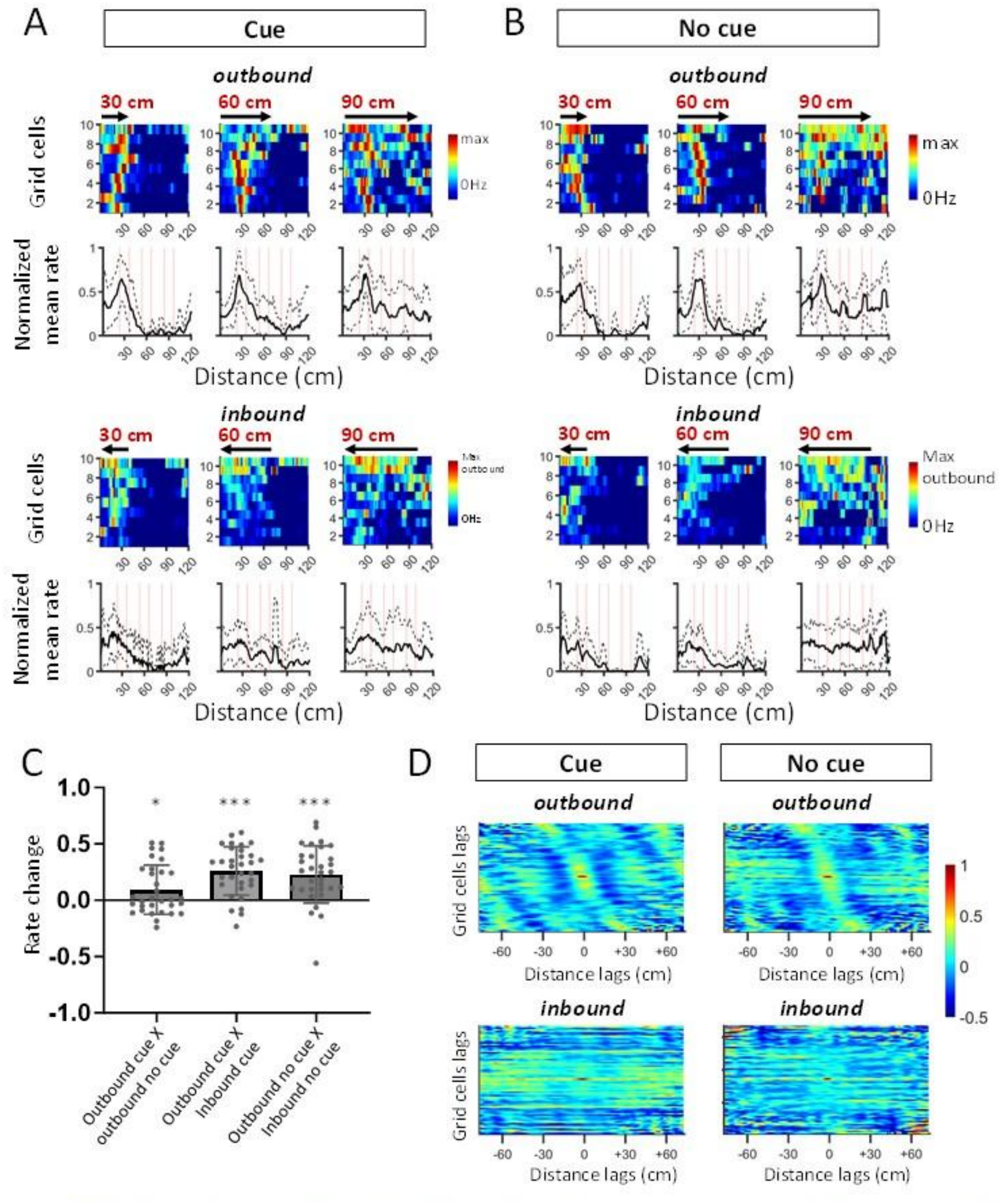
Grid cells activity in outbound and inbound runs. **A-B.** First row: color-coded rate map in both cue (A) and non-cue (B) conditions for all grid cells recorded during the task for each distance during outbound (top) and inbound runs (bottom). Second row : mean of normalized firing rate of all grid cells for each distance during outbound and inbound runs. The mean firing rate increases at the three distances during outbound, while the firing rate dropped for inbound runs. **C.** Average rate change between the rate maps of the outbound and the inbound runs, for cue and no-cue conditions. One-sample t-test (0 as hypothetical value), * p<0.05, *** p<0.001. **D.** Color-coded 2-dimensional correlation map (1st dimension (x) = firing rate map in 7.5cm bins, 2d dimension (y) = grid cells). Correlation maps for outbound runs show increased correlation values at 30 cm and 60 cm distance lags corresponding to the three distances of the task (30 cm, 60 cm and 90 cm). During inbound runs, no increased correlation values nor regularities are observed.

Finally, to test whether grid cells showed a distance-related firing pattern, we computed a two-dimensional autocorrelogram of a population activity matrix, with distance (2.5 cm bins) on the x-axis and individual grid cells on the y-axis. To build this matrix, we merged the activity of each grid cell recorded while the animal performed the task at the three distances (30, 60 and 90 cm). This analysis was carried out separately for the cue and no-cue conditions, and for outbound and inbound runs. We observed a clear, regular increase in correlation at lags of ±30 cm and ±60 cm in outbound runs of both cue and no-cue conditions, whereas no such regularity was observed for inbound runs (Figure 4D).

Altogether, these results show that grid cell activity dynamically changes according to the task demands, as observed for non-spatial cells : during outbound runs, grid cells were active at all learned distances, whereas during inbound runs their activity strongly decreased.

### Different LFP properties are observed during outbound and inbound runs

Previous studies showed that LFP oscillations influence distance estimation and goal-directed navigation [6], [31], [32]. We computed LFP spectrograms to analyze theta and gamma oscillations during outbound and inbound runs (Figure 5A).

**Figure 5:**
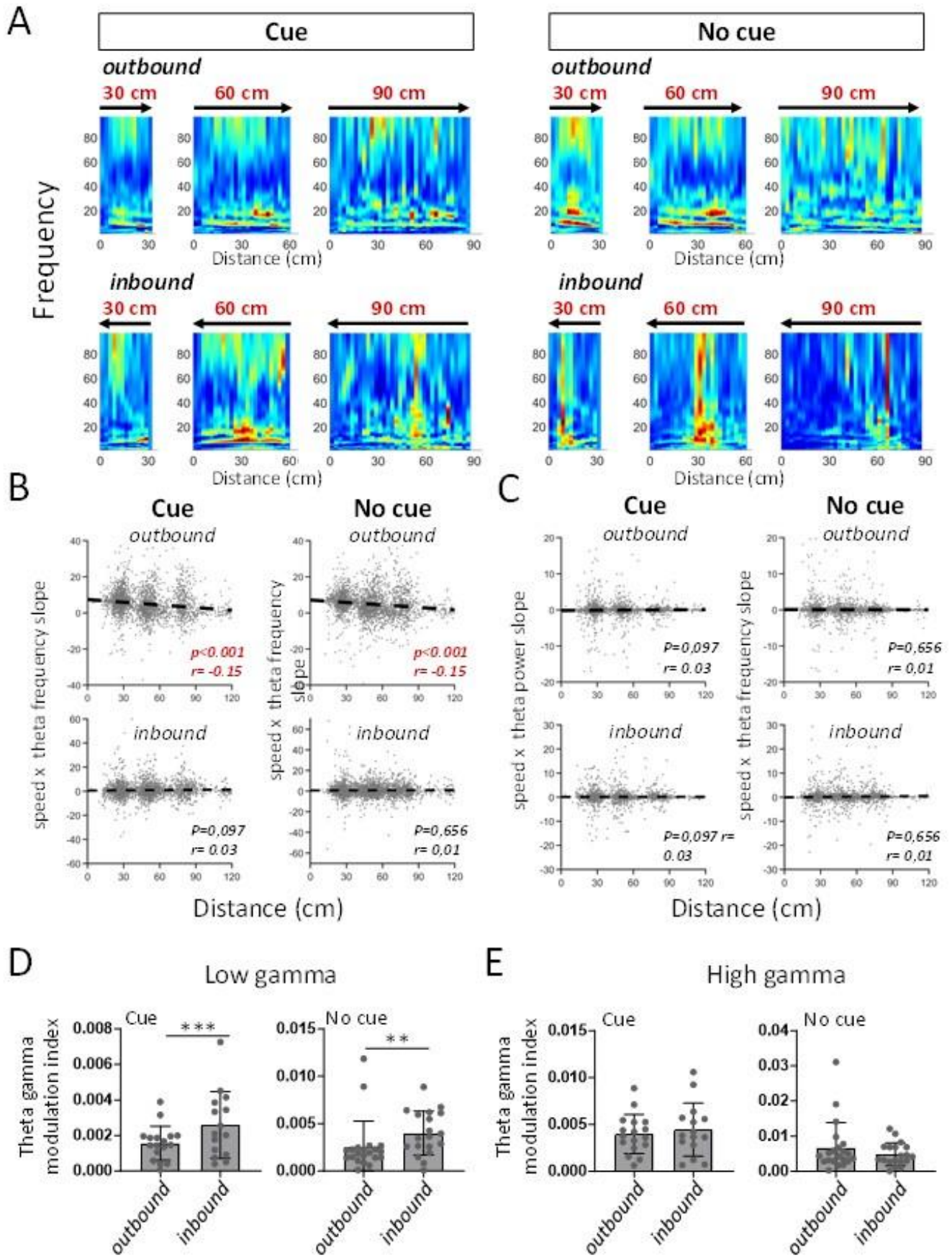
Frequency of theta oscillations decreased with distance estimated for outbound runs and theta-nested low gamma modulation increased during inbound runs. **A.** Spectrograms of local field potential (LFP) signal average across distances for each distances during outbound (top) and inbound (bottom) runs. **B.** Scatterplots showing the relation between the distance estimated and the speed-by-theta frequency during outbound (top) and inbound (bottom) runs for both cue (left) and no-cue (right) conditions. **C.** Scatterplots showing the relation between the distance estimated and the speed-by-theta power slope during outbound (top) and inbound (bottom) runs for both cue (left) and no-cue (right) conditions ; the Pearson correlation coefficient ‘r’ is indicated with its p value. **D-E.** Index of modulation of low gamma amplitude (D) or high gamma (E) by theta phase oscillations during outbound and inbound runs for cue (left) and no-cue (right) conditions. Wilcoxon, *** p<0.001, ** p<0.01.

To avoid possible biases due to differences in speed profile and in the theta–speed relationships across distance sessions, we extracted, for each run, the speed–theta frequency relationship and the speed–theta power relationship (slope). In outbound runs, the speed–theta frequency was negatively correlated with the distance traveled in both conditions (Figure 5B, p < 0.001). Similar results were obtained within each distance session (Supplementary Figure 5). In contrast, the speed–theta power did not correlate with distance in either condition (Figure 5C, n.s.). Altogether, these results point to theta frequency as a possible mechanism for distance estimation.

During inbound runs, animals were still engaged in the task by retracing the path they had just traveled. However, the reduced firing of MEC neurons at the three distances, together with the absence of a correlation between LFP theta oscillations and distance, suggests that inbound behavior may rely on a cognitive process other than distance computation, such as working memory. Theta-gamma cross-frequency coupling has been proposed as a mechanism for working memory : the phase of theta oscillations organizes and coordinates gamma-mediated neuronal activity, thereby facilitating the encoding, maintenance, and retrieval of information [33], [34], [35]. We therefore tested whether stronger theta-gamma coupling accompanies performance in inbound runs. We calculated the modulation index for low gamma (25-55Hz) and high gamma (55-100Hz), and found a significantly greater theta-low gamma coupling for inbound than for outbound runs, in both cue and no-cue conditions (Figure 5D–E ; Wilcoxon test, cue, p < 0.01 ; no-cue, p < 0.01). In contrast, the theta-high gamma coupling did not differ between runs and conditions (Wilcoxon test ; cue and no-cue, n.s.). These results confirm the existence of different neural states within the MEC network during inbound and outbound runs and point to a specific role of neural oscillations in the selection of the behavioral strategy.

### Theta-modulated MEC neurons were locked to specific phases of LFP theta oscillations

Because MEC neurons can show intrinsic rhythmic firing in the theta band (Figure 6A), we asked whether this may change with distances, similarly to LFP theta oscillations. About half of MEC neurons showed theta-modulated firing (Figure 6B), whose frequency decreased with distance in both cue and no-cue conditions (Figure 6C). A two-way ANOVA revealed an effect of distance (distance : F(2,723) = 3.687, p < 0.05), no effect of condition (F(1,723) = 0.4039, n.s.) and no condition X distance interaction (F(2,723) = 0.2065, n.s.). These results parallel the distance-dependent decrease of LFP theta frequency (Figure 5B).

**Figure 6:**
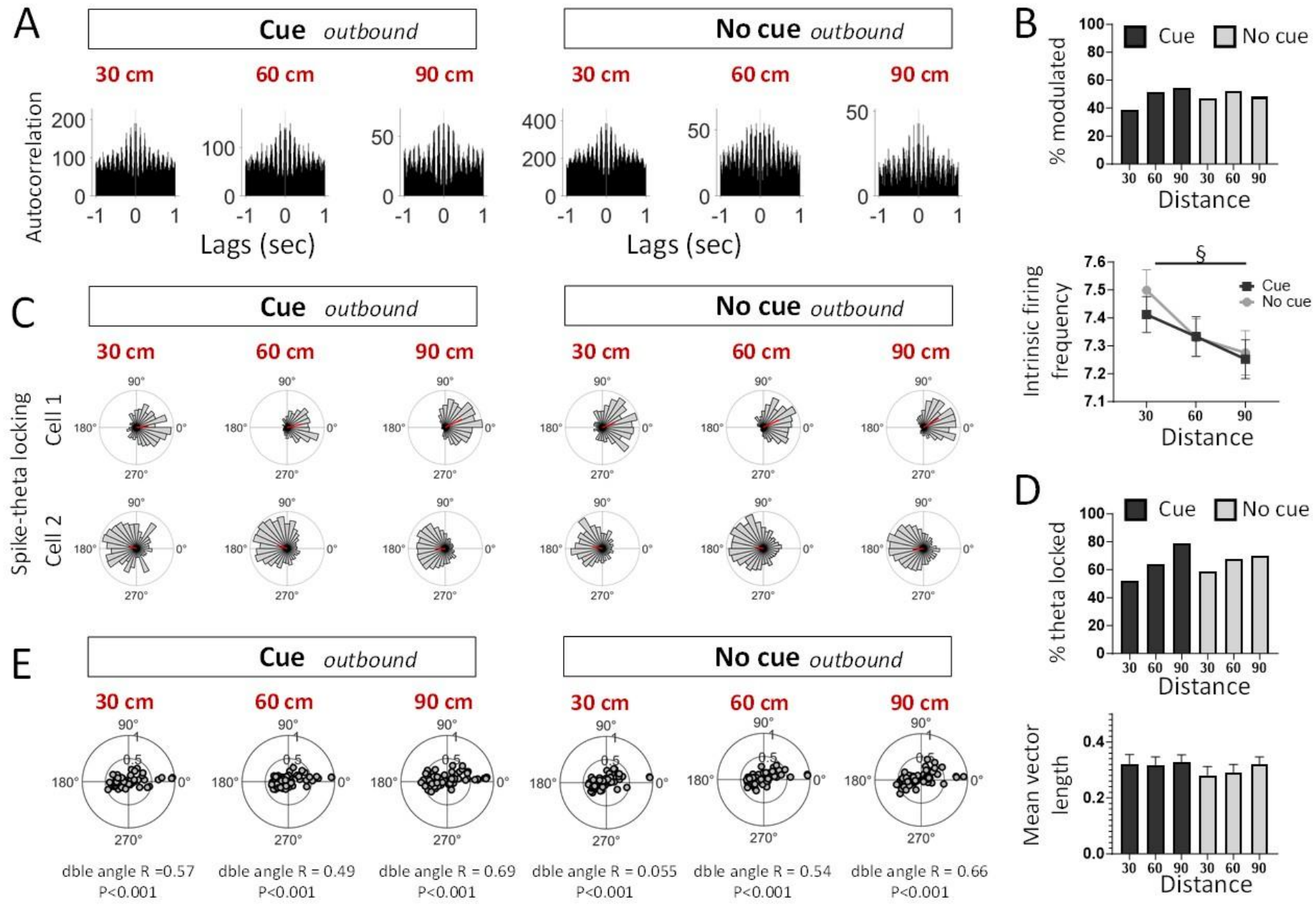
MEC neurons intrinsic firing is locked to LFP theta oscillations. **A.** Autocorrelograms of the firing activity of the firing activity of one theta-modulated MEC neuron for each distance during outbound runs for cue and no-cue conditions. **B.** Top : proportion of theta-modulated neurons in the MEC population for each distance and both cue and no-cue conditions. Bottom : Mean intrinsic frequency of theta-modulated neurons for each distance and both cue and no-cue conditions. Two way ANOVA, distance effect, § p<0.05. **C.** Examples of two theta-modulated neurons whose activity is locked to a specific phase of the LFP theta oscillations for all distances and both cue (left) and no-cue (right) conditions. Each example shows the circular distribution of LFP theta phase at which the spikes of the neuron appear. For each cell, the spike-theta locking is maintained at the same LFP theta phase (red arrow). **D.** Top : proportion of theta-locked neurons in the MEC population for each distance and both cue and no-cue conditions. Bottom : Mean vector length of spike-theta phase distribution for each distance and both cue and no-cue conditions. **E.** Circular distribution of LFP theta phase angles at which the spikes of each neuron are locked for each distance and cue (left) and no-cue (right) conditions. The double angle procedure of theta phase angle can be used to test the significance of a symmetric bimodality (mean Rayleigh vector length ‘r’, and Rayleigh test (p value)) and revealed that spike-theta locking is concentrated around two opposite LFP theta phases.

Intrinsic firing of MEC neurons was previously shown to be linked to LFP theta oscillations [36], [37]. We therefore analyzed spike–LFP theta coupling and found that more than half of theta-modulated MEC neurons were locked to a specific phase of the LFP theta oscillations (Figure 6C–D). Figure 6C shows two example neurons with spike-theta locking. The two cells are locked to opposite phases of the LFP theta oscillations, but each cell keeps the same preferred phase across distances and in both cue and no-cue conditions. The distribution of spike–theta phase locking across MEC neurons is bimodal (Figure 6D), as reported by previous studies [38], [39]. After a double-angle transformation, a statistically significant Rayleigh test confirmed that spike–theta locking is distributed between opposite LFP phases for all distances and in both conditions (Figure 6E). Finally, the mean vector length of the double-angle spike–theta phase did not change, indicating that spike–theta locking is preserved across distances and conditions (Figure 6F).

These results demonstrate that MEC neural firing is tightly locked to the LFP rhythm and that this coupling is systematically modulated by the distance the animal must travel in each session. Rhythmic firing of MEC neurons thus provides the animal with a signal of the current distance condition, which guides its navigation behavior.

## DISCUSSION

Our results reveal a remarkable dynamic reorganization of MEC activity during a spatial navigation task that relies on odometer. In this task, animals learned to reach one of the three target distances indicated by a platform (cue condition) in a linear track. After five minutes, the platform was removed and the animals had to run the same distance relying only on self-motion information (no-cue condition). We found that MEC neurons developed spatially selective firing at one or several learned distances in both the cue and no-cue conditions irrespective of whether neurons were categorized as grid cells or non-spatial cells during free exploration in an open-field. Overall, this activity was not confined to the target distance since in any given session the neurons fired at all learned distances. Moreover, this distance-related activity was maintained in both cue and no-cue conditions. These results suggest that the MEC neurons distance activity could either be established during the cue condition and subsequently maintained when animals rely on self-motion information alone, or reflects a universal spatial code that is used regardless of the sensory information available to solve the task.

The shift of non-spatial cells toward distance-related firing during the task indicates that distance is not encoded solely by neurons defined by their spatial firing properties, such as grid cells. Rather, neurons classified as non-spatial under standard exploration in an open-field can be recruited into task-dependent spatial representations. This observation is consistent with previous reports showing that MEC neurons lacking spatial firing in open-fields can develop place fields near visual landmarks during navigation on virtual linear tracks [13], [15]. Our results extend these findings by showing that such recruitment is not exclusively driven by well identified external landmarks but also occurs in behavioral tasks relying on self-motion information. Thus, the functional contribution of MEC neurons appears to depend not only on their intrinsic spatial properties but also on the behavioral context in which they are engaged.

Importantly, distance-related firing depends on animal path’s direction : MEC activity was prominent during outbound runs, when animals had to estimate the distance to travel, but was strongly reduced during inbound runs. Such rapid modification is particularly interesting for grid cells, since they are able to express different spatial codes depending on the behavioral demands : spatially periodic firing in the open-field, distance-related activity during outbound navigation, and markedly reduced firing during inbound navigation. Although previous studies have demonstrated that grid-cell activity can adapt to specific tasks and behavioral contexts [40], [41], [42], [43], our findings reveal a particularly pronounced and rapid reorganization of their activity within successive phases of a single behavioral process. This suggests that grid cells are not exclusively dedicated to maintaining a spatial metric but can participate to distinct functional representations according to the ongoing task. More broadly, the results support the idea that the MEC network can dynamically recruit or suppress neuronal activity to accommodate ongoing behavioral requirements.

The oscillatory dynamics provide further insight into the mechanisms underlying this reorganization. During outbound runs, theta frequency decreased with increasing target distance whereas theta power remained unchanged. A similar relationship was observed for the intrinsic rhythmic firing of MEC neurons, whose theta-band frequency also decreased with distance. Notably, neuronal activity remained phase-locked to LFP theta oscillations across distances and conditions, suggesting that rhythmic activity at population or single cell levels remained coordinated despite changes in the theta oscillations frequency. One possibility is that the LFP theta frequency provides an internal signal identifying the target distance on a given session, complementing the distance-related firing of MEC neurons. Alternatively, theta modulation may reflect a more general mechanism for selecting or maintaining task-relevant information, allowing the network to prioritize the distance representation required for the current behavioral condition. These interpretations are not mutually exclusive and they are both consistent with our previous results demonstrating a causal role of theta oscillations in distance estimation, using the same behavioral task [6].

In contrast to outbound runs, inbound navigation was characterized by a marked reduction of neuronal firing and increased theta-low-gamma oscillations coupling. Theta-gamma interactions have been implicated in the coordination of neuronal activity during memory processing, including encoding and retrieval [33], [34], [35]. The increased coupling during inbound runs may therefore reflect a shift in MEC network state. In particular, it could help maintain or retrieve information about the distance just traveled, supporting spatial working memory during the return trajectory. Notably, the increase in oscillatory coupling despite reduced neuronal firing suggests that the MEC remains functionally engaged during this task phase through a different mode of network coordination.

Taken together, our findings suggest that the MEC operates as a flexible functional network whose neuronal activity and oscillatory dynamics are rapidly reconfigured according to the behavioral demand. During outbound navigation, multiple MEC neurons encode learned distances, while theta dynamics may contribute to identifying the relevant target distance. During inbound navigation, distance-related firing is suppressed and theta-low-gamma coupling increases, potentially supporting the maintenance or retrieval of spatial information. Rather than relying on a single dedicated neuronal code, distance-based navigation may therefore emerge from the dynamic interaction between multiple neuronal populations and oscillatory mechanisms. Although our experiments focused on spatial distance, similar principles could support the estimation of other magnitudes, including time, and contribute more broadly to spatial cognition and memory.

## DATA AVAILABILITY

All electrophysiological and behavioral data supporting the findings of this study will be made available in an open-access repository upon publication.

## ACKNOWLEDGEMENTS

This work was supported by a grant from the Agence Nationale de la Recherche (ANR-21-CE37-0006-01), by the Centre National de la Recherche Scientifique (CNRS) and Aix-Marseille University (AMU). We thank the Spatial Cognition group for their insightful comments on the manuscript and the Olympic de Marseille. F.Capitano salary for this work was provided by the ANR grant. J-Y Montenay, L. Sylvander salaries were provided by Government annual funding from the CNRS and Aix Marseille University.

## ADDITIONAL INFORMATION

### Author contributions

F.S. designed the study. D.L. built the experimental setup. L.S. and P-Y.J. performed surgeries and recordings. F.C, L.S., J-Y.M and P-Y.J. analyzed data. All authors interpreted data and discussed results. J-Y.M., F.C., F.S and P.Y.J. wrote the manuscript. All authors commented and edited the manuscript.

### Ethical approval

All experiments in this study were approved by the French Ministry of Higher Education, Research and Innovation (ethical authorization APAFIS#9704-2017042515546323).

