## Supplementary Table, & Supplementary Figures for "Odometry-based navigation dynamically reshapes entorhinal coding"

### Supplementary information

| **Session** | **Distance** | **Rat 1** | | **Rat 2** | | **Rat 3** | | **Rat 4** | | **Total** | |
| --- | --- | --- | --- | --- | --- | --- | --- | --- | --- | --- | --- |
| | | *number of cells* | *number of grid cells* | *number of cells* | *number of grid cells* | *number of cells* | *number of grid cells* | *number of cells* | *number of grid cells* | *number of cells* | *number of grid cells* |
| **Cue** | **30** | 29 | 4 | 129 | 6 | 60 | 6 | 18 | 2 | 236 | 18 |
| | **60** | 25 | 3 | 125 | 10 | 67 | 4 | 18 | 3 | 235 | 20 |
| | **90** | 20 | 4 | 142 | 6 | 66 | 4 | 23 | 2 | 251 | 16 |
| **No-cue** | **30** | 26 | 4 | 129 | 6 | 57 | 6 | 16 | 2 | 228 | 18 |
| | **60** | 22 | 3 | 129 | 10 | 62 | 4 | 18 | 3 | 231 | 20 |
| | **90** | 18 | 4 | 136 | 6 | 64 | 8 | 21 | 2 | 239 | 20 |

**Supplementary Table : Summary of the cell distribution**

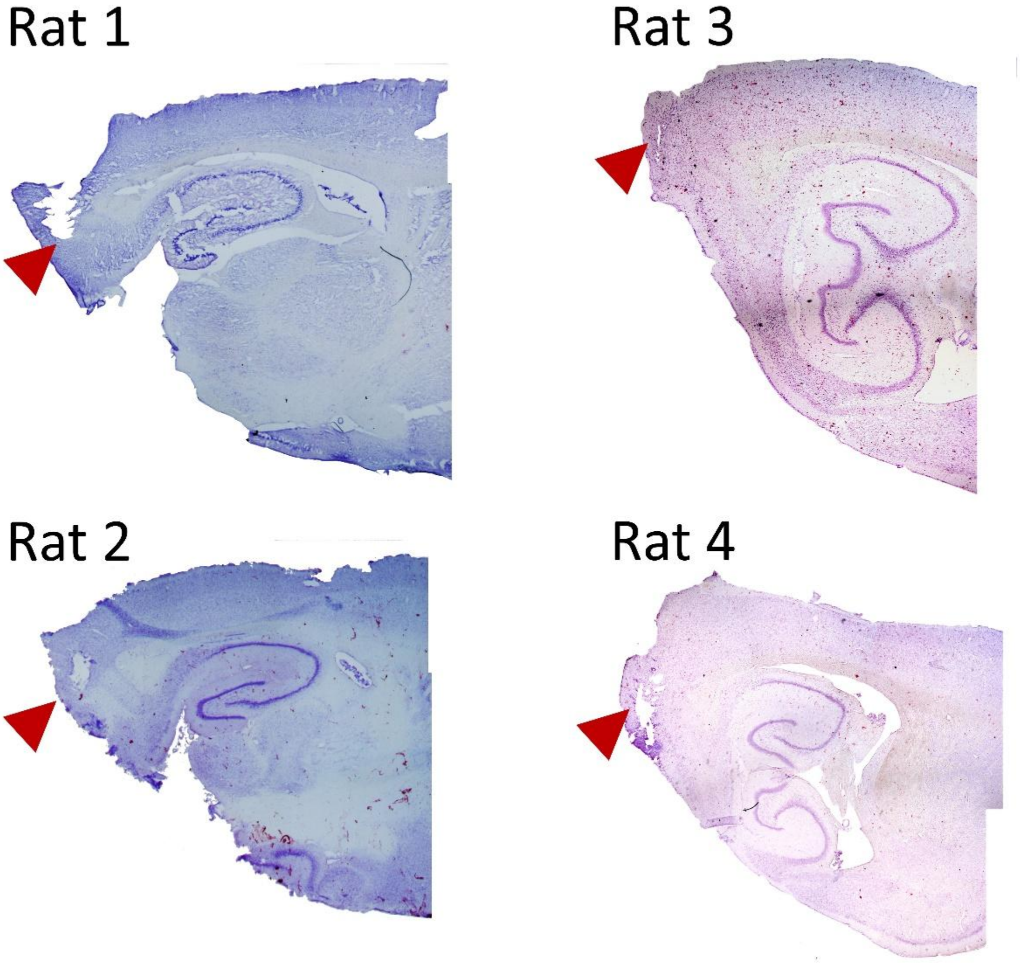


**Supplementary Figure 1 : Histology.**
Sagittal cresyl violet-stained brain sections showing the recording locations in the MEC of the 4 animals used in this study.

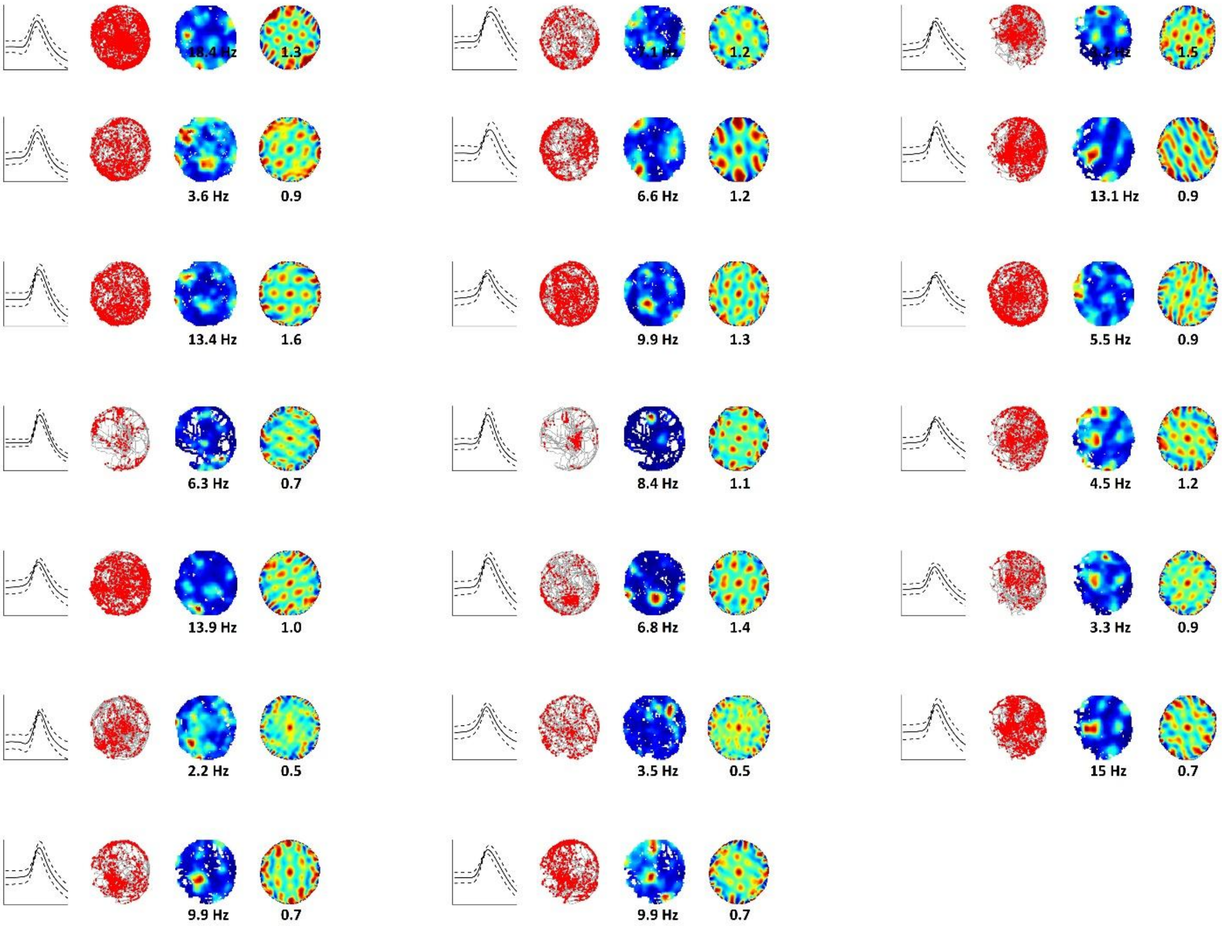


**Supplementary Figure 2 : Grid cells recorded in the study.**
For each of the twenty grid cells recorded in the study, the panels show the spike waveforms (left), the animal's trajectory (gray line) with spike locations (red dots) (middle left), the firing rate map (middle right), and the 2D spatial autocorrelogram (right). Rate maps are color-coded from blue (0 Hz) to red (peak rate), with cyan, yellow, and orange indicating progressively higher intermediate rates. Autocorrelograms are color-coded according to the correlation coefficient, from −1 (blue) to 1 (red). Peak firing rate and grid score are reported for each cell.

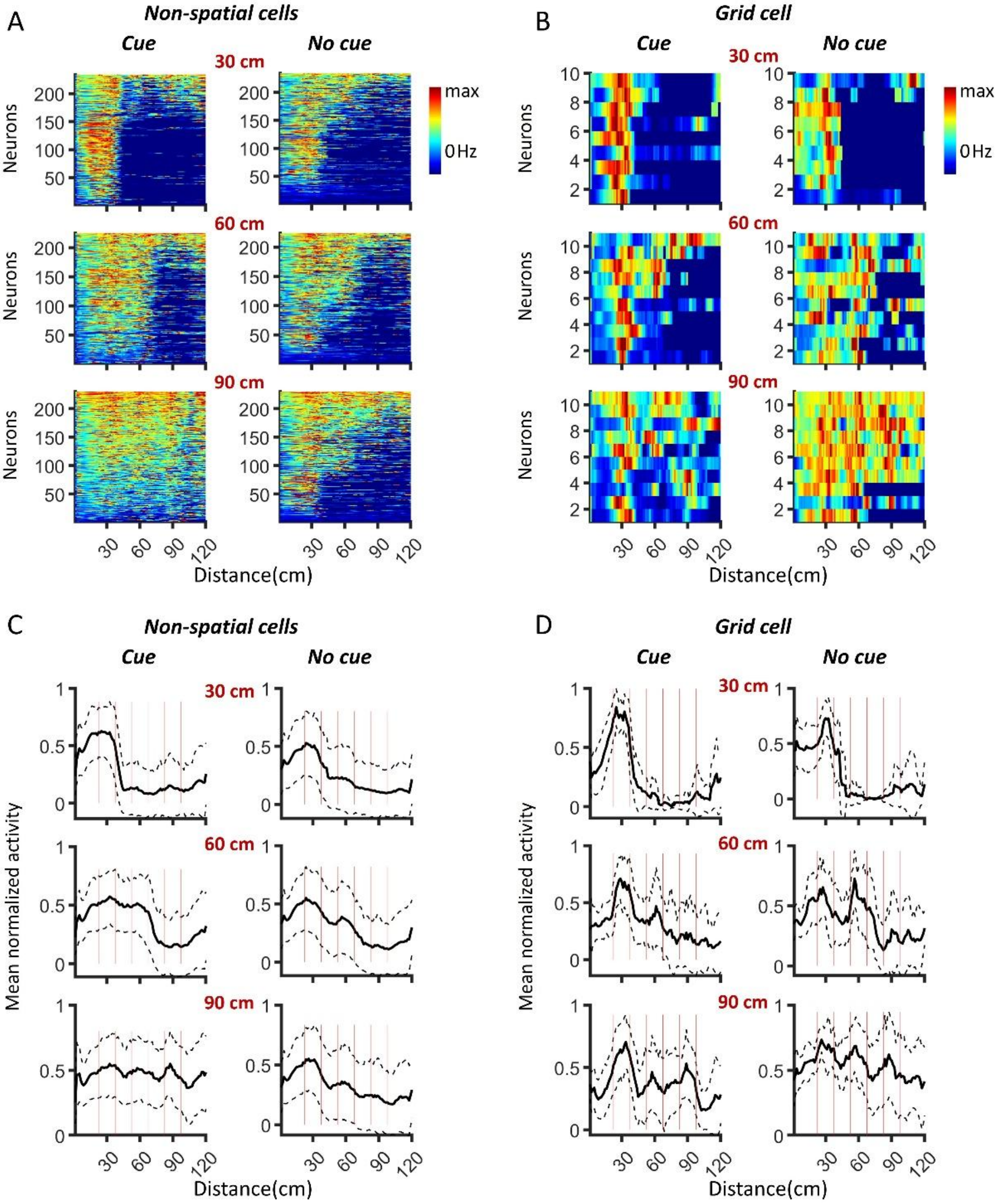


**Supplementary Figure 3 : MEC non spatial cells and grid cells fired at learned distances.**
**A-B.** Color-coded rate maps of all individual MEC non-spatial cells (A) and grid cells (B) in the cue (left) and no-cue (right) conditions for each target distance (top: 30 cm; middle: 60 cm; bottom: 90 cm).
**C-D.** Distribution of the mean normalized activity per bin for all MEC non-spatial cells (C) and grid cells (D). In both populations, activity increased at each of the three learned distances (30, 60, and 90 cm), regardless of the target distance the animal had to run before turning.

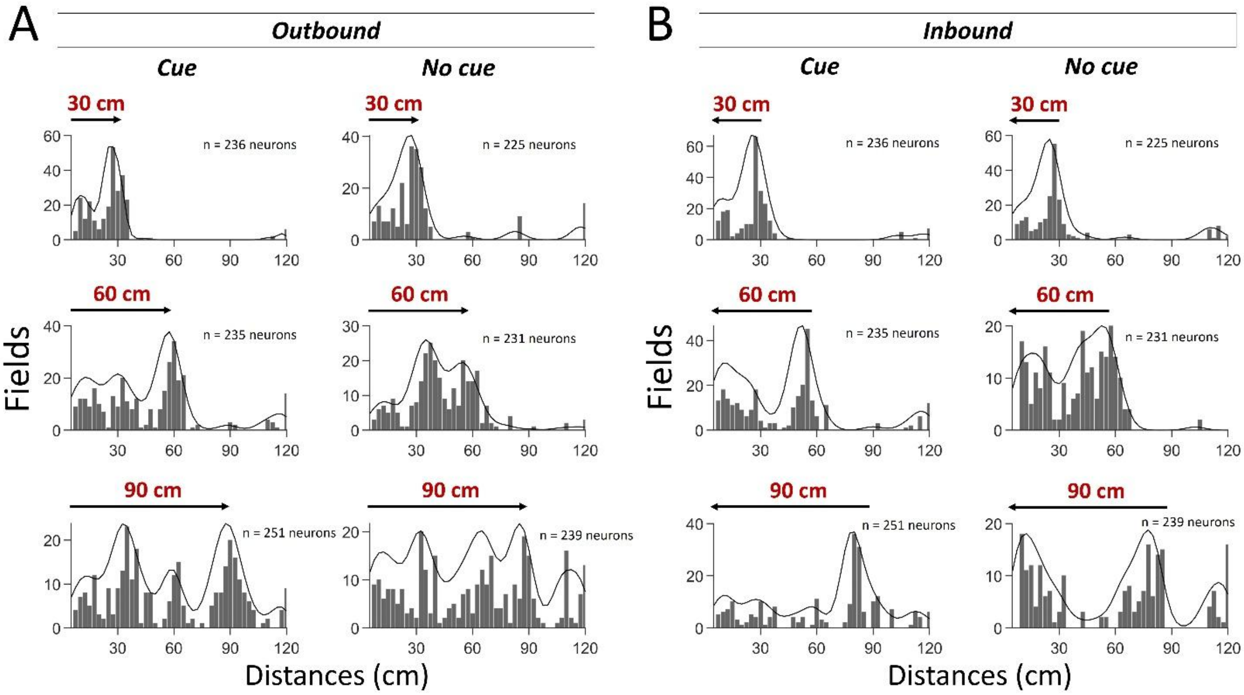


**Supplementary Figure 4 : Place fields in outbound and inbound runs.**
Distribution of detected place fields during outbound (A) and inbound (B) runs in the cue (left) and no-cue (right) conditions for each target distance.

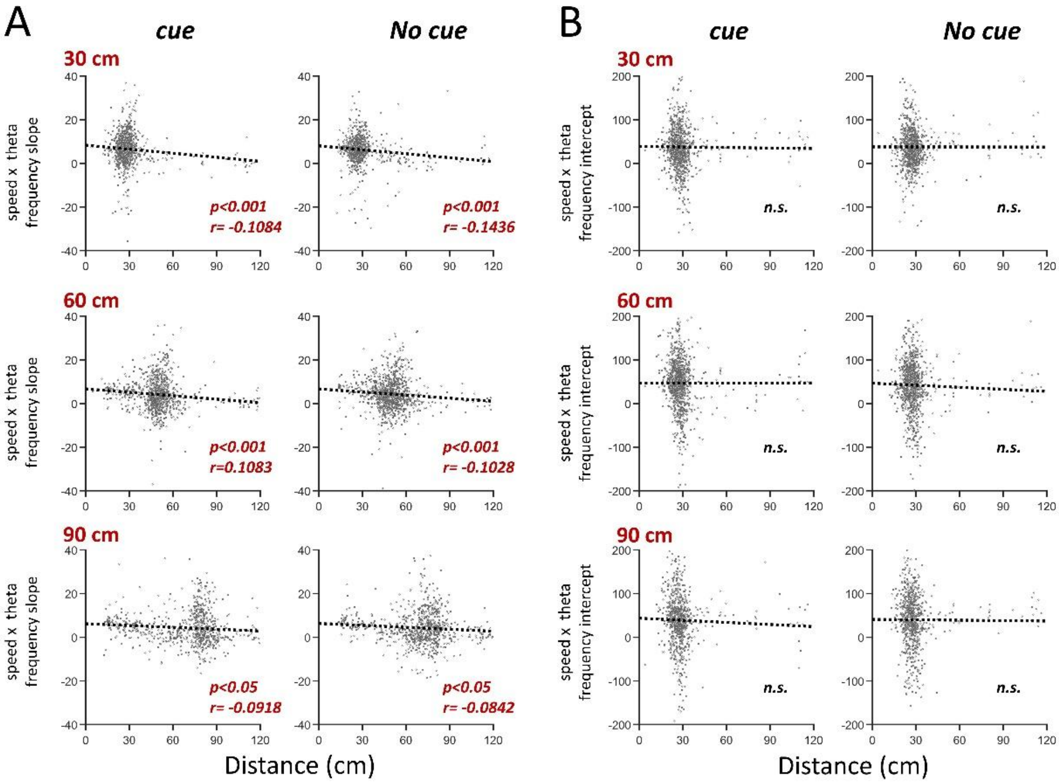


**Supplementary Figure 5 : Slope and intercept of the speed–theta frequency relationship in the cue and no-cue conditions for each target-distance session.**
Scatterplots showing the relationship between the animal’s estimated distance and the slope (A) and intercept (B) of the speed–theta frequency relationship in the cue (left) and no-cue (right) conditions for each distance. Each dot represents one round trip (outbound and inbound runs). Pearson's correlation coefficient (r) and the corresponding p-value are indicated (n.s., not significant).
